# Thermal acclimation sustains photosynthesis in cotton through increased carboxylation capacity per unit Rubisco under low water availability

**DOI:** 10.64898/2026.12.08.772465

**Authors:** Pawan Devkota, Nicholas G. Smith, Natasja van Gestel

**Author notes:** Correspondence: Pawan Devkota.

## Abstract

High temperature and low water availability frequently co-occur, yet how they jointly shape the biochemical basis of photosynthetic thermal acclimation is poorly studied. We grew Pima (*Gossypium barbadense*) and Upland (*G. hirsutum*) cotton at two growth temperatures (32/24 and 40/32 °C, day/night) and two water levels (80% and 40% field capacity), and measured temperature responses of light-saturated photosynthesis (A_sat_), maximum Rubisco carboxylation (V_cmax_) and electron transport (J_max_) rates, together with Rubisco content and Rubisco activase (RCA) isoform expression. High growth temperature raised the thermal optimum of A_sat_ by 1.3 °C and maintained A_sat_ at growth temperature. V_cmax25_ and J_max25_ increased by 49% and 40% without any change in Rubisco content, so apparent carboxylation capacity per unit Rubisco increased, while RCA-α expression decreased 2.7-fold. Low water availability did not reduce V_cmax25_ or J_max25_, but it constrained the upward shift in the thermal optimum of V_cmax_ and reduced Rubisco content only in plants grown at low temperature. Under low water availability, Upland shifted RCA expression from RCA-α towards RCA-β, whereas Pima did not. Thermal acclimation in cotton therefore relies on greater carboxylation capacity per unit Rubisco rather than greater Rubisco investment, with species-specific RCA regulation under water limitation.

**Highlight:** High temperature grown cotton increased V_cmax25_ by 49% without additional Rubisco and water limitation constrained the thermal shift of carboxylation, suggesting acclimation via capacity per unit Rubisco and species-specific Rubisco activase regulation.

## Introduction

Photosynthesis is the primary process by which plants assimilate atmospheric carbon into biomass. Photosynthetic carbon assimilation, however, depends on the coordinated regulation of several biochemical processes that are highly sensitive to environmental change. Climate change is altering growth environments that plants experience, with rising temperatures and more frequent drought events often occurring concurrently (Zhou *et al*., 2026). These concurrent changes constrain both carbon fixation capacity and metabolic balance (Croce *et al*., 2024; Oishy *et al*., 2025). Although plants possess substantial capacity for physiological acclimation (Gjindali and Johnson, 2023), how the photosynthetic machinery adjusts to simultaneous changes in temperature and soil water availability remains poorly understood.

Temperature is one of the strongest environmental controls of photosynthesis. Increasing global mean temperatures and temperature extremes are projected to constrain future plant carbon assimilation (IPCC, 2023). Net CO_2_ assimilation rate follows an approximately parabolic instantaneous response to leaf temperature, increasing to a maximum at the thermal optimum (T_opt_) and then declining at higher temperatures (Berry and Björkman, 1980; Medlyn *et al*., 2002; Posch *et al*., 2019). The rising limb reflects the exponential temperature dependence of enzyme-catalyzed reactions, mainly the maximum carboxylation rate of Ribulose-1,5-bisphosphate (RuBP) carboxylase/oxygenase (Rubisco; V_cmax_) and the maximum rate of electron transport capacity for regeneration of RuBP (J_max_) (Farquhar *et al*., 1980; Medlyn *et al*., 2002). Above T_opt_, assimilation rates decline because: (i) photorespiration rises disproportionately as Rubisco specificity for CO_2_ and CO_2_ solubility relative to O_2_ decrease (Jordan and Ogren, 1984; Sage and Kubien, 2007; Lin *et al*., 2012); (ii) J_max_ peaks at a lower temperature than V_cmax_ and declines as thylakoid membranes become more fluid (Yamori *et al*., 2014; Posch *et al*., 2019); (iii) Rubisco activase (RCA), which removes inhibitory sugar phosphates from Rubisco catalytic sites, is thermally labile, so the activation state of Rubisco reduces at high temperatures (Feller *et al*., 1998; Crafts-Brandner and Salvucci, 2000); and (iv) higher vapor pressure deficit induces stomatal closure, thereby restricting CO_2_ diffusion into the leaf (Carmo-Silva *et al*., 2012).

Plants grown at warmer temperatures shift the entire response curve to the right, raising T_opt_ and maintaining or increasing net assimilation at the new growth temperature, a process termed thermal acclimation (Berry and Björkman, 1980; Yamori *et al*., 2014). Three coordinated adjustments contribute to this shift (Gjindali and Johnson, 2023). First, the T_opt_ of V_cmax_ and J_max_ may increase, so that capacity peaks at higher temperatures. In the peaked Arrhenius function, this upward shift is achieved through a decrease in the entropy (ΔS) and, in some species, an increase in activation energy (H_a_) (Hikosaka *et al*., 2006; Kattge and Knorr, 2007). Second, capacity at a common reference temperature (V_cmax25_ and J_max25_) may change. High temperature grown leaves can sustain similar carboxylation rates as low temperature grown leaves with less Rubisco due to faster kinetics, so V_cmax25_ and Rubisco content are commonly reduced or unchanged, saving nitrogen without sacrificing carbon gain (Gesch *et al*., 2003; Benomar *et al*., 2019; Cavanagh *et al*., 2022). J_max25_ typically declines more than V_cmax25_, lowering the J_max25_ : V_cmax25_ ratio and shifting the temperature at which assimilation transitions between Rubisco and RuBP-regeneration limitation (Hikosaka *et al*., 2006; Kattge and Knorr, 2007). Third, Rubisco activation can be adjusted through RCA, whose thermal sensitivity is a major cause of the decline in assimilation rate above T_opt_ (Crafts-Brandner and Salvucci, 2000; Sharkey, 2005).

RCA occurs as two major isoforms, a redox-regulated α isoform and a shorter β isoform, which differ in their thermal properties (Salvucci and Crafts-Brandner, 2004). Therefore, the shift in RCA expression has been associated with sustained Rubisco activation at high temperatures (Law *et al*., 2001; DeRidder and Salvucci, 2007). These changes in RCA regulation may therefore represent an important molecular mechanism contributing to photosynthetic thermal acclimation (Scafaro *et al*., 2016; Degen *et al*., 2021). The relative contribution of these mechanisms, however, varies among species, indicating that the biochemical basis of thermal acclimation is not universal (Feller *et al*., 1998; Sage and Kubien, 2007).

High temperature frequently co-occurs with reduced soil water availability, and the two can interact to modify photosynthetic acclimation (Carmo-Silva *et al*., 2012; Perdomo *et al*., 2017). The primary response to low soil water is a reduction in stomatal conductance (g_s_) (Merilo *et al*., 2018; Grossiord *et al*., 2020; Gao *et al*., 2021), which affects acclimation in two ways. First, reductions in g_s_ reduce the intercellular CO_2_ concentration (C_i_), limiting the substrate for Rubisco carboxylation, so maintaining carbon gain requires sustaining greater carboxylation capacity per unit leaf area (Prentice *et al*., 2014). This would counteract the warming-induced reduction in V_cmax25_ and Rubisco content, such that water limited plants may need to increase Rubisco investment at high growth temperature. Second, lower g_s_ reduces transpirational cooling, raising leaf temperature (Lu *et al*., 1998; Hatfield and Prueger, 2015; Pilon *et al*., 2018). Water limited leaves therefore experience a hotter growth environment, which requires a larger upward shift in the T_opt_ of V_cmax_ and J_max_ and further adjustment of RCA isoform expression.

The capacity to coordinate adjustments in enzyme kinetics, abundance and regulation, and to recalibrate them as water availability changes, is likely to determine which genotypes sustain carbon gain and biomass under variable environmental conditions (Way and Yamori, 2014; Kumarathunge *et al*., 2019). Here, we tested these acclimation strategies in two major cultivated cotton species that differ in growth habit and environment. Upland cotton (*Gossypium hirsutum*) dominates global production and is grown across broad thermal and moisture regimes, whereas Pima cotton (*G. barbadense*) is cultivated over a narrower range, largely under irrigation, and has been selected in part for high stomatal conductance and leaf cooling (Lu *et al*., 1998). Under the hot and dry conditions, Upland has historically produced higher yield than Pima (Kittock, 1979; Witt *et al*., 2020). We grew both species under a factorial combination of two growth temperatures and two levels of soil water availability and measured gas exchange, the temperature responses of V_cmax_ and J_max_, Rubisco content, and RCA-α and RCA-β expression.

We hypothesized that net assimilation rate and biomass would be largely maintained across growth temperatures through coordinated biochemical and molecular adjustments, but that low water availability would constrain these acclimation responses, resulting in reduced photosynthetic performance and growth under concurrent high growth temperature and low water availability. Specifically,

i. Photosynthesis would acclimate to high growth temperature, resulting in an upward shift in the thermal optimum (T_opt_) of light-saturated assimilation (A_sat_) accompanied by corresponding shifts in the T_opt_ of V_cmax_ and J_max_. We expected that high temperature grown plants would sustain carboxylation rates with less Rubisco, so Rubisco content, V_cmax25_ and J_max25_ would be reduced or unchanged. Finally, to sustain Rubisco activation despite the thermal sensitivity of RCA, RCA expression would shift toward the more thermostable isoform.
ii. Low water availability would modify this acclimation through stomatal regulation, with two opposing effects. Reduced stomatal conductance would raise leaf temperature by limiting transpirational cooling, which alone would raise T_opt_, but it would also reduce C_i_ and constrain biochemical adjustment. We therefore expected low water availability to raise T_opt_ in plants grown at low temperature, but to limit the additional upward shift in T_opt_, and the acclimation of photosynthetic capacity, Rubisco content and RCA expression, when combined with high growth temperature.
iii. Upland cotton, given its broader environmental tolerance, would adjust biochemical capacities and regulate the RCA isoform more strongly than Pima cotton in response to combined high growth temperature and low water availability, allowing it to better maintain A_sat_ and biomass across our experimental treatments.

## Materials and Methods

### Plant material and growth conditions

The experiment was conducted under controlled environmental conditions in the Department of Biological Sciences at Texas Tech University, Lubbock, Texas, USA. We grew two cotton species, Pima cotton (*Gossypium barbadense* L.; USDA-ARS, Lubbock, TX) and Upland cotton (*Gossypium hirsutum* L. cv. Coker), in 6 liters pots filled with a 70:30 (v/v) mixture of peat and sand. Three seeds were sown per pot and later thinned to one healthy seedling per pot.

Plants were grown in Percival LED41L2 growth chambers programmed with a 14 h photoperiod. Light intensity was ramped gradually from 0% at 07:30 h to 100% (approximately 1200 µmol m^− 2^ s^−1^ photosynthetic photon flux density (PPFD)) at 14:00 h and decreased to 0% by 21:30 h. Chamber CO_2_ concentration was not controlled and relative humidity was set at 70%. We added 100 mL of 210 ppm Hoagland solution twice a week to supplement nutrients to plants.

### Experimental design

The experiment was conducted using a factorial design with three factors - growth temperature, soil water availability, and cotton species - each with two levels. Growth temperature treatments included low temperature (32/24 °C, day/night) and high temperature (40/32 °C, day/night) using two growth chambers. Soil water availability treatments consisted of high soil water availability (80% field capacity, FC) and low soil water availability (40% FC), maintained by daily pot weighing (Imakumbili, 2019). Low soil water availability was imposed by withholding irrigation until the 40% FC was reached, which required approximately three days under high and five days under low temperature conditions. The species treatment included Pima and Upland cotton, evaluated in two separate experimental runs. Within each chamber, we randomized all pots and rotated them frequently to reduce positional effects.

All plants were grown at the low temperature and high soil water availability conditions for three weeks before being subjected to their respective treatment. Temperature and soil water treatments were then applied, and plants were maintained under treatment conditions for 2 weeks. To synchronize leaf developmental stage for gas exchange measurements, treatments were staggered with a three-day interval between replicates. Each treatment combination was replicated six times.

### Gas exchange measurement

Gas exchange measurements were taken two weeks after the initiation of treatments on the youngest fully expanded leaf, which developed after the onset of treatment, using a LI-6800 portable photosynthesis system (LI-COR Biosciences, Lincoln, NE, USA). We generated dynamic carbon dioxide response curves (A/C_i_ curves) under saturating light (2000 µmol m^−2^ s^−1^ PPFD) and 55% relative humidity using the Dynamic Assimilation Technique (Saathoff and Welles, 2021). We recorded A/C_i_ curves at six leaf temperatures (16, 22, 28, 34, 40, and 46 °C) under constant relative humidity of 55%. Each curve started at a reference CO_2_ concentration of 420 µmol mol^−1^, ramped down to 20 µmol mol^−1^, and then increased to 1650 µmol mol^−1^ at a constant rate of 200 µmol mol^−1^ min^−1^. After reaching the maximum CO_2_ concentration, the system was allowed to stabilize for 90 s. Gas exchange data were logged every 5 s during the ramping sequence.

### A/C_i_ curve and temperature response curve fitting

We fit A/C_i_ curves using the ‘fitaci’ function in the ‘plantecophys’ package in R (Duursma, 2015), based on the biochemical model of C_3_ photosynthesis described by Farquhar *et al*. (1980). The model estimated the maximum rate of Rubisco carboxylation (V_cmax_) and the maximum rate of electron transport (J_max_). Dark respiration values were not supplied to the model; instead, they were estimated during the fitting process. Separate A/C_i_ curves were fit for each measurement temperature, allowing estimation of V_cmax_ and J_max_ across the temperature gradient for each plant.

The response of A_sat_ to leaf temperature was fit for each plant using the peaked response function as described by June *et al*. (2004):

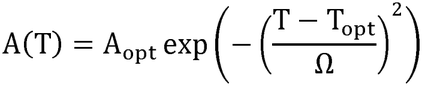

where T is the mean measured leaf temperature (°C), A_opt_ is assimilation at the thermal optimum T_opt_ and Ω is the difference in temperature from T_opt_ at which A falls to 37% of A_opt_, an index of curve breadth.

The temperature response of V_cmax_ and J_max_ was modeled using the modified peaked Arrhenius function of Medlyn *et al*. (2002):

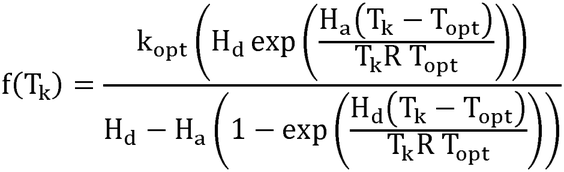

where T_opt_ (°C) is the optimum temperature for V_cmax_ or J_max_, T_k_ is leaf temperature, R is the universal gas constant (8.314 J mol^−1^ K^−1^), k_opt_ (µmol m^−2^ s^−1^) is the value of V_cmax_ or J_max_ at the optimum temperature, H_a_ (J mol^−1^) is the activation energy describing the exponential increase below the optimum, and H_d_ is the deactivation energy that characterizes the exponential decline in photosynthesis above the optimum (assumed to be 200,000 J mol⁻¹).

### Leaf samples collection and biomass harvesting

We collected leaf samples for Rubisco quantification and Rubisco activase (RCA) gene expression analysis. For RCA gene expression, ∼2 mg of fresh tissue was excised from the same leaf used for A/Ci curve measurements. Samples were placed in 2 mL microcentrifuge tubes containing 1 mL of RNAlater solution (Invitrogen, Carlsbad, CA, USA), flash frozen in liquid nitrogen, and stored at –80 °C until processing. Half of the sampled leaf was scanned, oven-dried at 65 °C for 72 h and used to estimate specific leaf area (SLA). For Rubisco quantification, ∼1 g of fresh leaf tissue was collected, flash frozen in liquid nitrogen, and stored at –80 °C.

After leaf sampling, we harvested leaf, shoot, and root biomass. Roots were hand-picked and washed thoroughly to remove adhering potting media. All harvested tissues were oven-dried at 65 °C for 72 h, and dry weights were recorded.

### Rubisco quantification using ELISA assay

We quantified Rubisco protein content using a plant Rubisco ELISA kit (AVIVA Systems Biology, San Diego, CA, USA). Fresh leaf tissue (0.5 g) was ground in 3 mL of sample extraction buffer using a mortar and pestle. The homogenate was incubated at 4 °C for 30 min. Samples were then centrifuged at 5000 rpm for 10 min, and the supernatant was collected for analysis.

The ELISA assay was performed following the manufacturer’s protocol. Briefly, 50 µL of each sample was added to wells pre-coated with a Rubisco-specific antigen, followed by the addition of 50 µL of antibody. After mixing, plates were incubated at 37 °C for 1 h. Wells were then aspirated and washed twice with 200 µL of wash buffer. Next, we added 100 µL of HRP-conjugate to each well, incubated at 37 °C for 1 h, and washed the wells five times. Following this, 90 µL of TMB substrate was added, and the plates were incubated at 37 °C for 20 min. The reaction was stopped by adding 50 µL of stop solution. We measured absorbance at 450 nm and 540 nm using an Agilent BioTek Synergy H1 Multimode Reader (Agilent Technologies, Santa Clara, CA, USA). To correct for optical imperfections, readings at 540 nm were subtracted from those at 450 nm. Rubisco concentrations were calculated using a standard curve generated using standards provided with the kit.

### RNA extraction and RT-qPCR for RCA gene expression

Frozen leaf samples were finely ground in liquid nitrogen using a pre-chilled mortar and pestle to minimize RNA degradation during tissue disruption. We extracted total RNA from the powdered tissue using the Spectrum™ Plant Total RNA Kit (Sigma-Aldrich, St. Louis, MO, USA) following the manufacturer’s instructions. Briefly, plant cells were lysed, and contaminants such as cellular debris, proteins, polysaccharides, and phenolic compounds were removed through a combination of physical disruption and chemical separation. The released RNA was bound to a silica-based spin column membrane, washed to eliminate residual impurities, and eluted in 50 µL of the provided elution buffer. RNA concentration and quality were then determined using a NanoDrop 2000 spectrophotometer (Thermo Fisher Scientific, Waltham, MA, USA).

We quantified the expression of Rubisco activase (RCA), RCA-α and RCA-β isoforms, using RT-qPCR with a one-step kit on a QuantStudio 5 system (Thermo Fisher Scientific, Waltham, MA, USA). Each reaction contained 75 ng of total RNA, 0.2 µM of each primer, and reagents supplied with the kit in a final volume of 12.125 µL. The cotton ubiquitin gene (GhUBQ7) served as the housekeeping gene for normalization. The thermal cycling program consisted of reverse transcription at 50 °C for 15 min, initial denaturation at 95 °C for 2 min, and 40 amplification cycles of 95 °C for 15 s and 60 °C for 1 min. The RCA-α gene was amplified using the forward sequence TCCTTGTTCCAAGCTCCCAT and reverse sequence TTGCCTCCCCAAATACCCAA, RCA-β expression was amplified with the forward sequence CACTATGCTGTCATGAGCTCCTAT and reverse sequence CCATCCATGTTGTTGTCCAAGT, and GhUBQ7 expression was amplified using the forward sequence AGAAGACCTACACCAAGCCC and reverse sequence GCCCACACTTACCGCAATAG. Relative expression levels were calculated using the 2^−ΔΔCt^ method.

### Statistical analysis

The statistical analyses were performed in two stages. First, physiological parameters were estimated for each plant using the ‘plantecophys’ package (Duursma, 2015) for A/Ci curve fitting and ‘minpack.lm’ package (Elzhov *et al*., 2023) for temperature-response curve fitting. These plant-level estimates were then analyzed with linear mixed effects models fitted using the ‘lmer’ function from the ‘lme4’ package (Bates *et al*., 2015). Growth temperature, soil water availability, species, and their interactions were included as fixed effects. Since the experiment involved staggered planting, the planting date was included as a random intercept.

Net CO_2_ assimilation (A_sat_), stomatal conductance to water (g_sw_), and the intercellular CO_2_ concentration (C_i_) at ambient CO_2_ were taken from steady-state measurements at a reference CO_2_ of 420 µmol mol^−1^ before each A/C_i_ curve. To test for homeostasis, each plant was evaluated at the measurement temperature closest to its growth temperature (34 °C for plants grown at low and 40 °C for plants grown at high temperature). A_sat_, g_sw_, and C_i_/C_a_ at that temperature were analyzed with the mixed-effects model. Temperature response parameters of A_sat_ (T_opt_, A_opt_ and Ω) were analyzed using the same mixed-effect model structure.

For V_cmax_ and J_max_, the parameters of the peaked Arrhenius function (k_opt_, T_opt_ and H_a_) were analyzed as plant level responses. Photosynthetic capacities at 25 °C (V_cmax25_ and J_max25_) and the ratio J_max25_: V_cmax25_ were also calculated for each plant and analyzed with the same mixed-effects model. Rubisco concentration was analyzed for each plant using the same linear mixed model structure.

For RCA gene expression, technical replicates were averaged to get one value per plant for each isoform (RCA-α and RCA-β). Expression was normalized to reference gene by calculating ΔCt = Ct(target) − Ct(reference). Statistical analyses were performed on −ΔCt values using the same mixed-effects model structure. For visualization, expression level was presented as fold change (2^−ΔΔCt) relative to the low growth temperature, high water availability treatment within each species. Fold changes and their standard errors were obtained by back-transforming estimated marginal means and contrasts of −ΔCt. Aboveground and belowground biomass, and root: shoot ratio was analyzed with the same mixed-effects model structure.

Model assumptions were evaluated using the ‘DHARMa’ package (Hartig *et al*., 2026). All traits were analyzed without transformation, assuming a Gaussian error distribution, except Rubisco concentration, which was natural log transformed to meet normality assumptions. The significance of fixed effects was assessed using Type II Wald chi-square test using the ‘Anova’ function from the ‘car’ package (Fox and Weisberg, 2018). For significant main effects and interactions, pairwise comparisons were performed using the ‘emmeans’ package (Lenth *et al*., 2025) and p-values were adjusted with Tukey’s method. Data visualization was performed using the ‘ggplot2’ package (Wickham, 2009). All analyses and visualization were performed in R version 4.5.2 (R Core Team, 2025).

## Results

### Assimilation rate and stomatal conductance at growth temperature

Growth temperature did not affect A_sat_ when measured at the leaf temperature closest to the respective growth temperature (χ^2^ = 0.68, P = 0.41) across all species and water treatments (P > 0.05 for all interactions; Supplementary Table S1). A_sat_ was therefore maintained across growth temperatures in both species (Fig. 1a,b). The interaction of soil water availability and species was significant (χ^2^= 4.09, P = 0.043). Low soil water availability increased A_sat_ in Upland by 69.5% but did not change it in Pima (Fig. 1a,b).

**Fig. 1.**
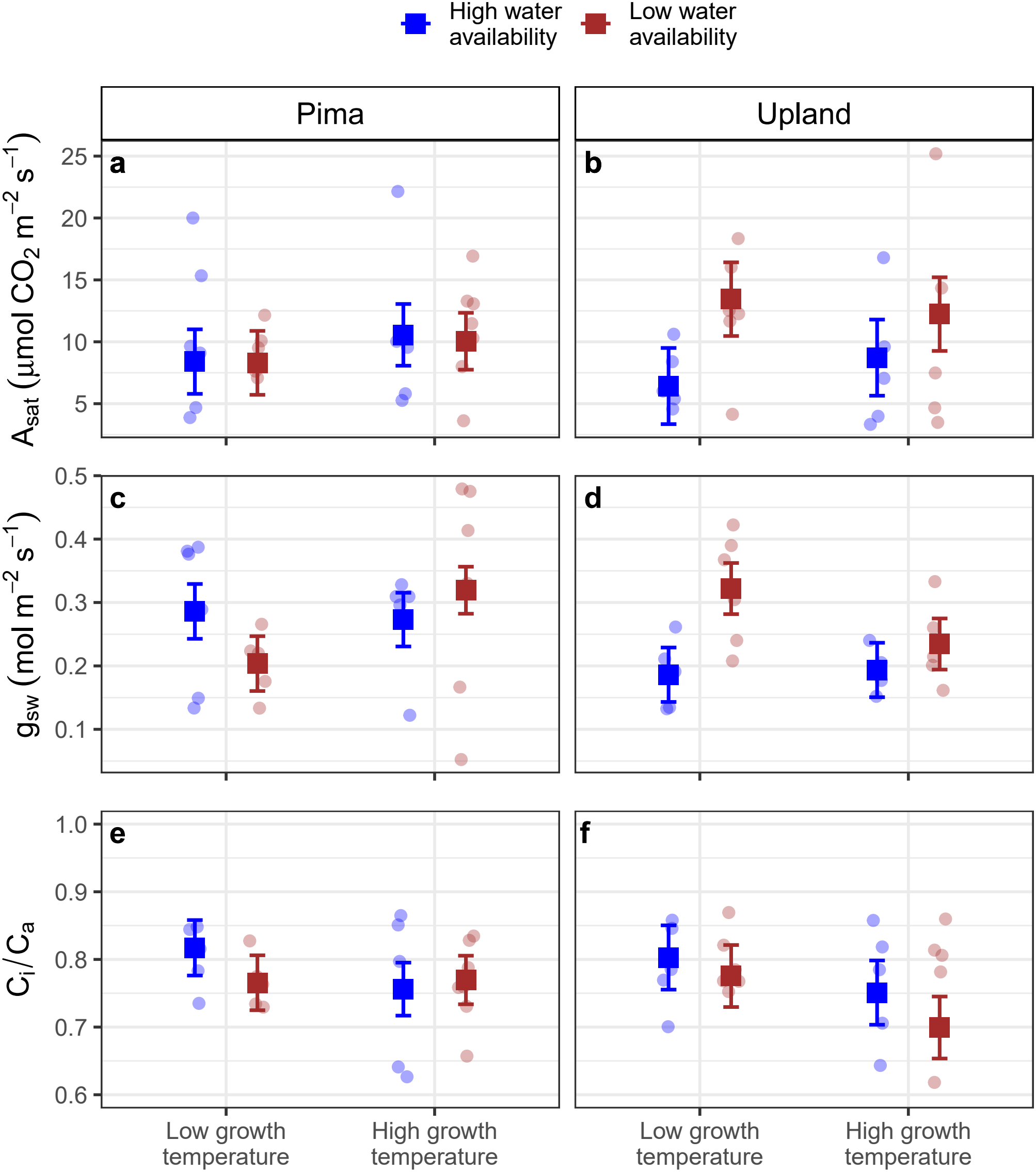
Leaf gas exchange of Pima (*Gossypium barbadense*; left panels) and Upland (*Gossypium hirsutum*; right panels) cotton measured at leaf temperature closest to each plant’s growth temperature. Light-saturated net CO_2_ assimilation (A_sat_) of Pima (a) and Upland (b). Stomatal conductance to water (g_sw_) of Pima (c) and Upland (d). Ratio of intercellular to ambient CO_2_ concentration (C_i_/C_a_) of Pima (e) and Upland (f). Measurements were made at a reference CO_2_ of 420 µmol mol^−1^ and at a leaf temperature of 34 °C for low-temperature-grown plants and 40 °C for high-temperature-grown plants. Squares show marginal means ± SE estimated from linear mixed models and circles show individual plant measurements (n = 5–6 per treatment). Alt text: Six dot plots comparing Pima and Upland cotton grown at low or high temperature under high or low water availability. Light-saturated assimilation did not differ between growth temperatures; low water availability increased it in Upland. Stomatal conductance under low water was higher at high temperature in Pima and lower in Upland. The ratio of intercellular to ambient CO_2_ was slightly lower in plants grown at high temperature.

For g_sw_, the three-way interaction between growth temperature, water availability, and species was significant (χ^2^ = 3.86, P = 0.049; Supplementary Table S1). Under high water availability, growth temperature did not change g_sw_ in either species (P > 0.05 in both cases). Under low water availability, the growth temperature effects on g_sw_ differed between species. High growth temperature increased g_sw_ in Pima by 56.8%, but decreased g_sw_ in Upland by 27.2% (Fig. 1c,d). C_i_/C_a_ was 5.8% lower in plants grown at high temperature (growth temperature: χ^2^ = 4.27, P = 0.039), with no significant interactions with water availability or species (Fig. 1e,f; Supplementary Table S1).

### Temperature response of net assimilation

Across all treatments, A_sat_ showed a peaked response to leaf temperature. It increased from 16 °C to a maximum between 26 °C and 28 °C and declined steeply above 34 °C, approaching zero at 46 °C (Fig. 2a,b). In both species, A_sat_ of plants grown at high temperature was higher than that of plants grown at low temperature across most of the measured temperature range, and the difference was largest in Upland under high water availability (Fig. 2a,b). High growth temperature increased thermal optimum of A_sat_ by 1.3 °C (χ^2^ = 4.64, P = 0.031; Fig. 2c,d), with no interaction with water availability or species (P > 0.05 in both cases; Supplementary Table S2). High growth temperature also increased A_opt_ by 32.4% (χ^2^ = 5.64, P = 0.018; Fig. 2e,f), with no interaction with water availability or species (P > 0.05 in both cases; Supplementary Table S2). The effect of water availability on A_opt_ differed between species (χ^2^ = 4.86, P = 0.027; Supplementary Table S2). Low water availability increased A_opt_ by 59.3% in Upland but not in Pima (Fig. 2e,f). The breadth of the response (Ω) was not affected by any treatment factors (Supplementary Table S2; Fig. 2g,h).

**Fig. 2.**
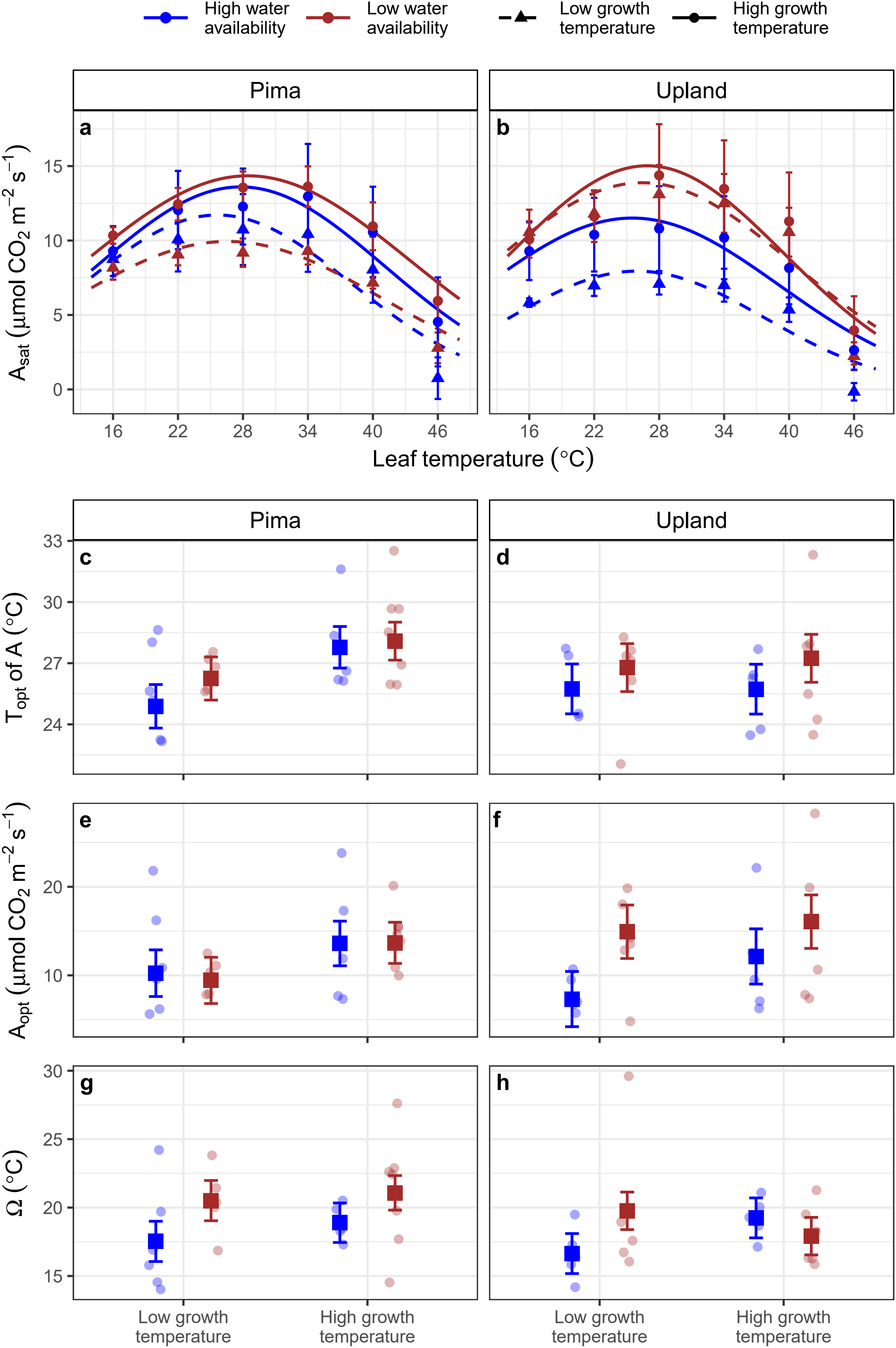
Temperature response of light-saturated net CO_2_ assimilation (A_sat_) in Pima (*Gossypium barbadense*; left panels) and Upland (*Gossypium hirsutum*; right panels) cotton. A_sat_ measured at six leaf temperatures in Pima (a) and Upland (b). Shapes show means ± SE of plants at each set point. Lines show the modelled A_sat_ using June *et al*. (2004), calculated using the mean fitted parameters of each treatment. Dashed lines and triangles indicate low growth temperature, solid lines and circles indicate high growth temperature. Thermal optimum of A_sat_ (T_opt_) in Pima (c) and Upland (d). A_sat_ at the thermal optimum (A_opt_) in Pima (e) and Upland (f). Breadth of the temperature response (Ω), the temperature difference from T_opt_ at which A_sat_ declines to 37% of A_opt_ in Pima (g) and Upland (h). In (c–h), squares show marginal means ± SE from linear mixed-effects models, and circles show individual plants (n = 5–6 plants per treatment). Alt text: Two line graphs show A_sat_ rising from 16 °C to a peak near 26–28 °C and falling towards zero at 46 °C, with higher rates in plants grown at high temperature. Six dot plots show that high growth temperature raised the thermal optimum and the peak rate, while the breadth of the response did not differ among treatments.

### Temperature response of V_cmax_ and J_max_

The maximum rate of Rubisco carboxylation (V_cmax_) and the maximum electron transport capacity (J_max_) both showed peaked responses to leaf temperatures in all treatments, rising steadily until reaching an optimum temperature (T_opt_) after which they declined (Fig. 3a–d). Averaged across treatments, V_cmax_ peaked at 40.2 ± 0.4 °C (range of treatment means 39.3–42.0 °C) and J_max_ at 33.3 ± 0.3 °C (31.7–34.8 °C).

**Fig. 3.**
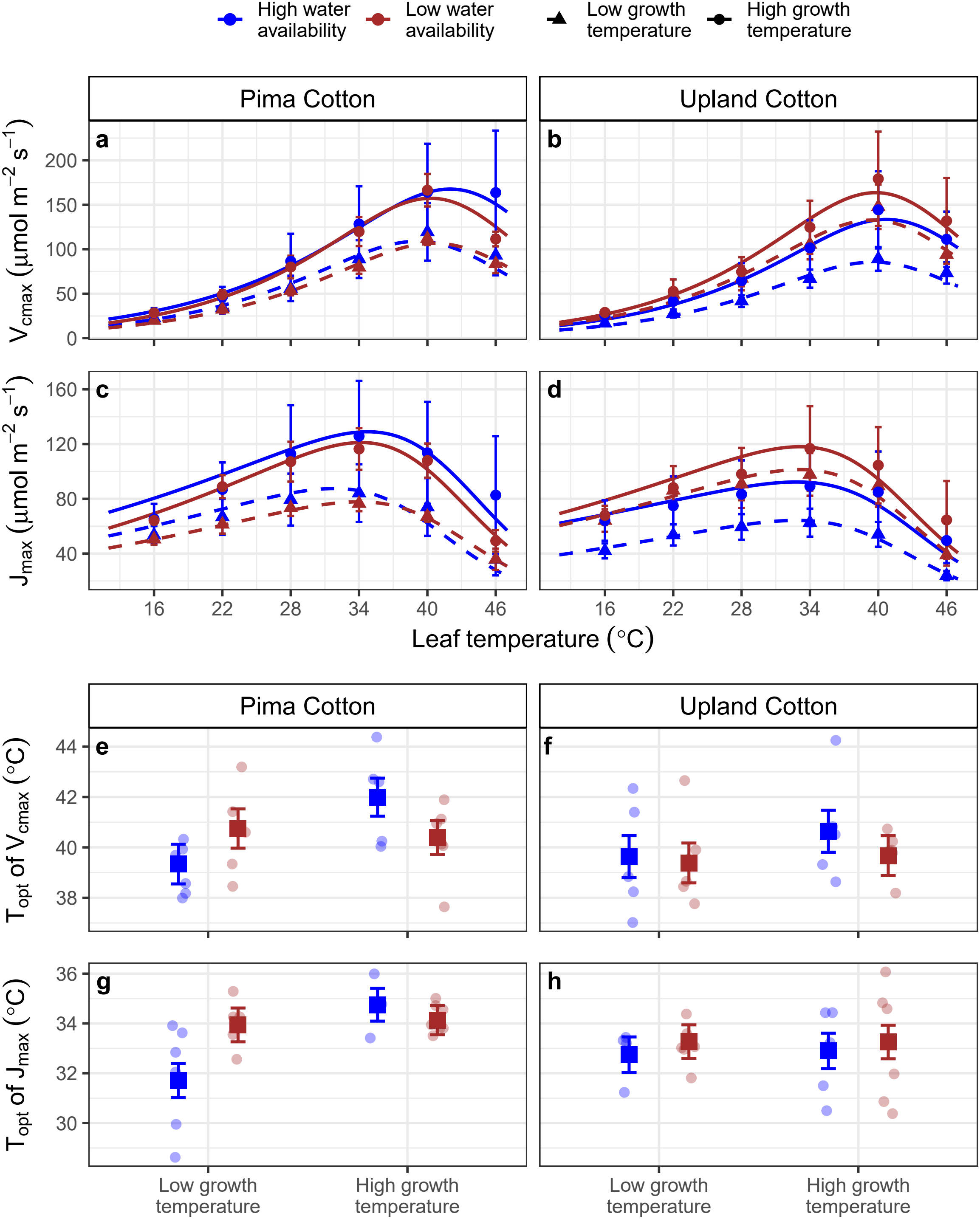
Temperature response of the maximum carboxylation rate of Rubisco (V_cmax_) and the maximum rate of electron transport (J_max_) in Pima (*Gossypium barbadense*; left panels) and Upland (*Gossypium hirsutum*; right panels) cotton. V_cmax_ of Pima (a) and Upland (b), and J_max_ of Pima (c) and Upland (d), estimated from A/C_i_ curves at six leaf temperatures. Symbols show means ± SE of plants at each set point. Lines show the peaked Arrhenius function (Medlyn *et al*., 2002) calculated from the mean fitted parameters of each treatment. Dashed lines and triangles indicate low growth temperature; solid lines and circles indicate high growth temperature. Thermal optimum (T_opt_) of V_cmax_ in Pima (e) and Upland (f), and T_opt_ of J_max_ in Pima (g) and Upland (h), derived from the peaked Arrhenius function fitted to each plant. Squares show marginal means ± SE estimated from linear mixed models, circles show individual plant measurements (n = 5–6 per treatment). Alt text: Four line graphs show peaked temperature responses, with J_max_ peaking near 33 °C and V_cmax_ near 40 °C. Four dot plots show that high growth temperature raised the thermal optimum of V_cmax_ only under high water availability, and that the thermal optimum of J_max_ did not differ among treatments.

There was a significant interaction between growth temperature and soil water availability on the T_opt_ of V_cmax_ (χ^2^ = 3.88, P = 0.049; Supplementary Table S3). Specifically, higher growth temperature increased T_opt_ of V_cmax_ by 1.83 °C under high water availability (P < 0.05), but did not change it under low water availability (P > 0.05; Fig. 3e,f). The T_opt_ of J_max_ was not significantly influenced by growth temperature, water treatment, or their interaction in either species (P > 0.05 in all cases; Supplementary Table S3; Fig. 3g,h). Activation energies of V_cmax_ and J_max_ were also unaffected by each of the fixed effects included in the model (P > 0.05 in all cases; Supplementary Table S3; Supplementary Fig. S1a–d).

### Biochemical photosynthetic capacity and Rubisco abundance

High growth temperature increased photosynthetic capacity at 25 °C. V_cmax25_ increased by 48.7% (χ^2^ = 8.39, P = 0.004; Fig. 4a,b) and J_max25_ by 40% (χ^2^= 7.90, P = 0.005; Fig. 4c,d) in plants grown at high temperature compared to those grown at low temperature. Neither soil water availability nor species, including their interactions with growth temperature, had significant effects on V_cmax25_ and J_max25_ (P > 0.05 in all cases; Supplementary Table S4). Photosynthetic capacities estimated at their respective T_opt_ showed a similar pattern, with V_cmax_ and J_max_ increasing by 58.3% (χ^2^ = 9.41, P = 0.002) and 54.5% (χ^2^= 7.71, P = 0.005), respectively, in plants grown at high temperature compared to those grown at low temperature (Supplementary Fig. S1e–h), with no significant effects of soil water availability, species, or their interactions (P > 0.05 in all cases; Supplementary Table S4). The ratio J_max25_ : V_cmax25_ decreased by 4.1% at high growth temperature compared to low growth temperature (χ^2^ = 4.01, P = 0.045; Fig. 4e,f), with no significant effects of soil water availability, species, or their interactions (P > 0.05 in all cases; Supplementary Table S4). Rubisco content was significantly affected by the interaction between growth temperature and soil water availability (χ^2^ = 4.54, P = 0.033; Supplementary Table S4). At low growth temperature, low water availability reduced Rubisco concentration by 71% (P = 0.002), whereas at high growth temperature it had no significant effect (P > 0.05; Fig. 4g,h). Rubisco concentration did not differ between species (Supplementary Table S4).

**Fig. 4.**
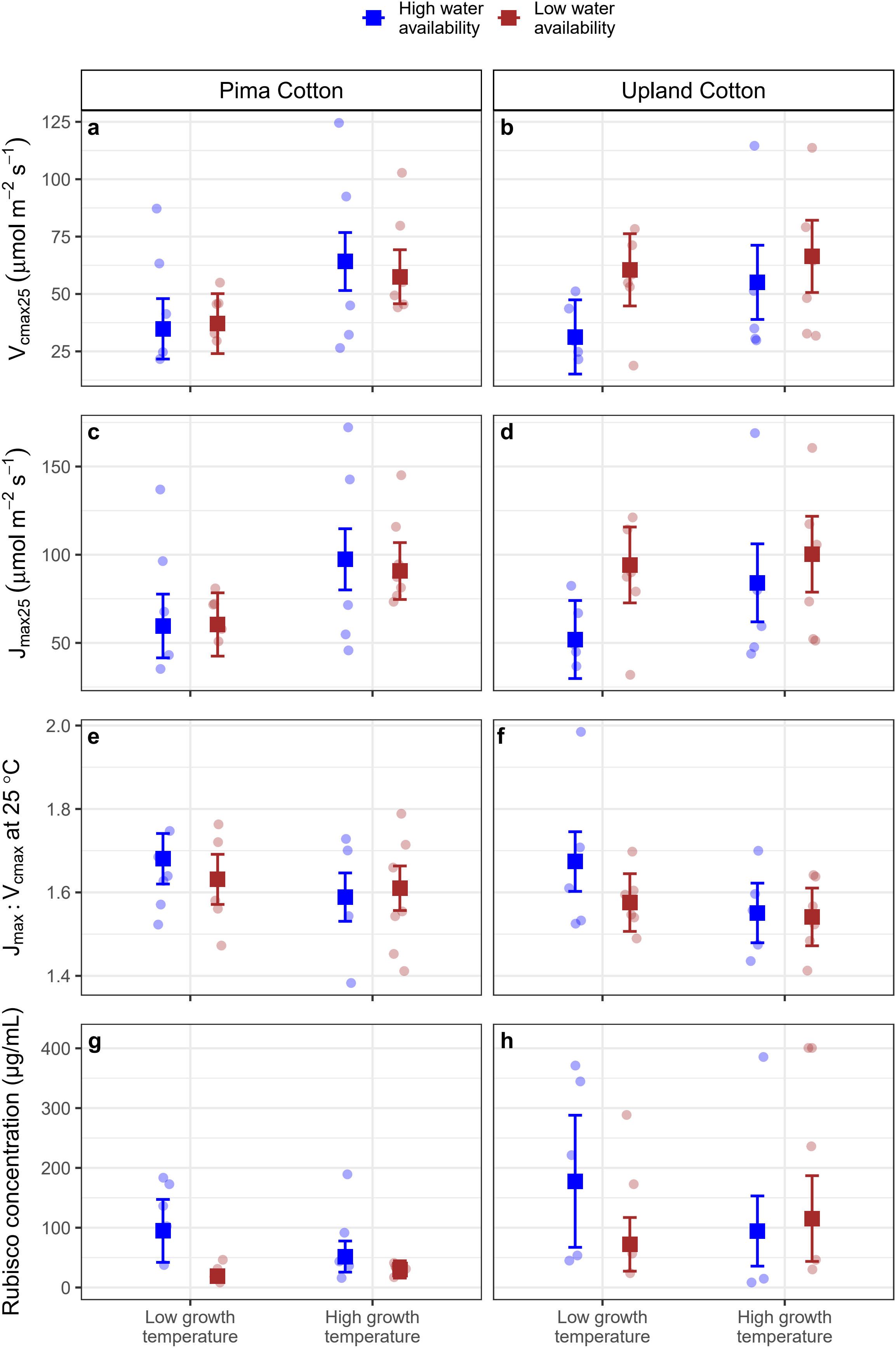
Biochemical photosynthetic capacity at 25 °C in Pima (*Gossypium barbadense*; left panels) and Upland (*Gossypium hirsutum*; right panels) cotton. Maximum rate of Rubisco carboxylation at 25 °C (V_cmax25_) in Pima (a) and Upland (b). Maximum rate of electron transport at 25 °C (J_max25_) in Pima (c) and Upland (d). J_max25_: V_cmax25_ ratio in Pima (e) and Upland (f). Rubisco concentration in Pima (g) and Upland (h). Photosynthetic parameters (a–f) were estimated from peaked Arrhenius functions fitted to each plant, whereas Rubisco concentration (g,h) was quantified using an ELISA assay. Squares show estimated marginal means ± SE from linear mixed models, and circles show individual plant measurements (n = 5–6 per treatment). Alt text: Eight dot plots. V_cmax25_ and J_max25_ were higher in plants grown at high temperature in both species, and the J_max25_ to V_cmax25_ ratio was slightly lower. Rubisco concentration was reduced by low water availability only in plants grown at low temperature.

### Rubisco activase (RCA) isoform expression

High growth temperature reduced RCA-α expression by 2.7-fold (χ^2^ = 3.94, P = 0.047; Fig. 5a,b) as compared to low growth temperature, but the interactions with water availability and species were not significant (P > 0.05 in both cases; Supplementary Table S5). We observed a significant interaction of water availability and species (χ^2^= 6.11, P = 0.013; Supplementary Table S5) on RCA-α expression. Low water availability reduced RCA-α expression 10.3-fold in Upland (P < 0.05) but did not change it in Pima cotton (P > 0.05; Fig. 5a,b). Growth temperature had no effect on RCA-β expression and the interactions with other factors were also not significant (P > 0.05 in all cases). The water availability and species interaction was significant (χ^2^ = 4.91, P = 0.027; Supplementary Table S5). Low water availability increased RCA-β expression 20-fold in Upland (P < 0.05; Fig. 5c) but did not change it in Pima (P > 0.05; Fig. 5d). Under low water availability, Upland therefore reduced RCA-α and increased RCA-β expression, shifting expression toward the β isoform.

**Fig. 5.**
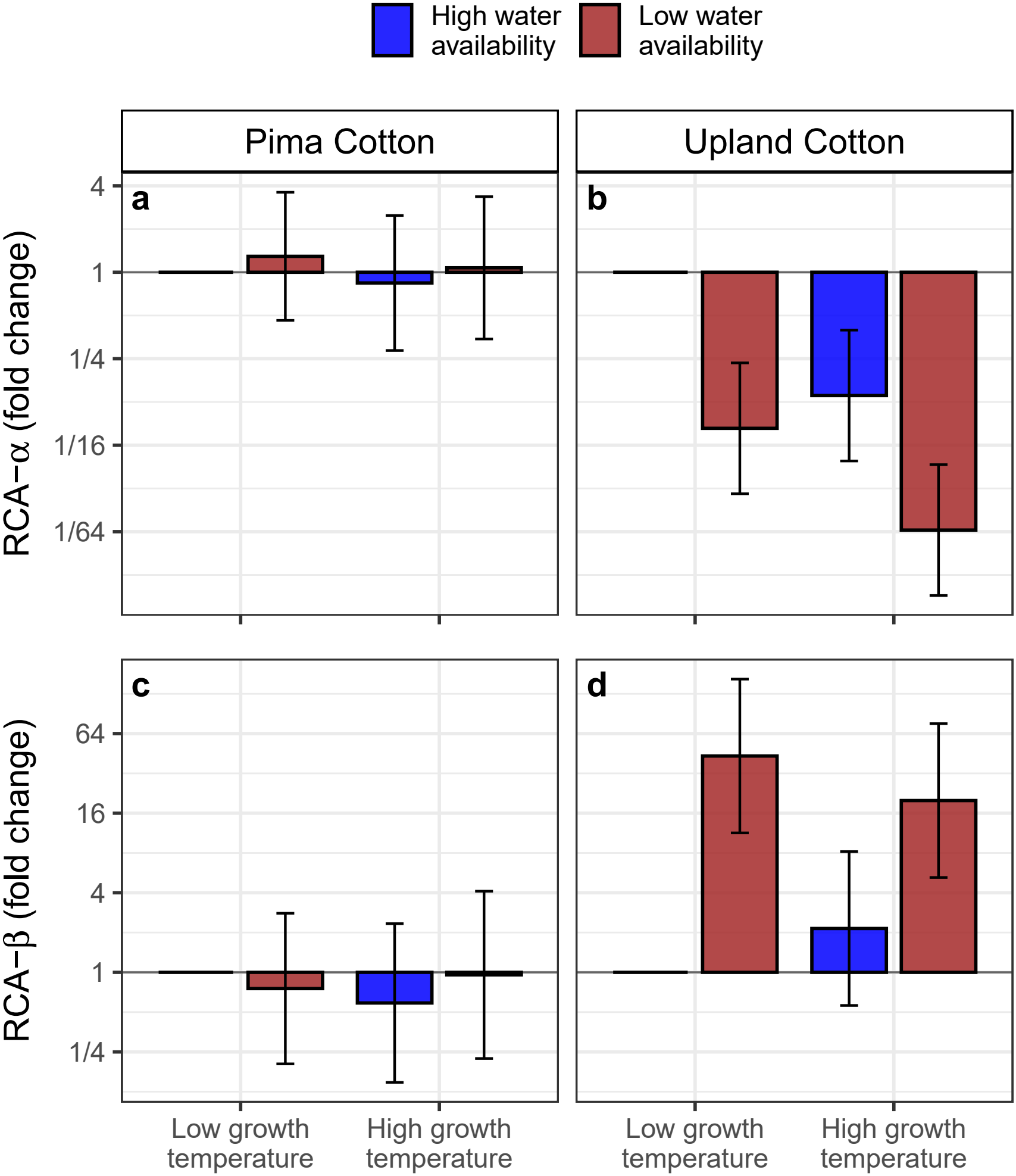
Rubisco activase (RCA) isoform expression in Pima (*Gossypium barbadense*; left panels) and Upland (*Gossypium hirsutum*; right panels) cotton. RCA-α abundance in Pima (a) and Upland (b). RCA-β abundance in Pima (c) and Upland (d). The transcript level is shown as fold change (2^−ΔΔCt) relative to the low growth temperature, high water availability treatment of the same species, after normalization to the ubiquitin reference gene (GhUBQ7). Fold changes are shown on a log_2_ scale. Error bars are SE of the contrast with the control treatment, which therefore has no error bar (n = 5 per treatment). Alt text: Four bar graphs of fold change in gene expression. High growth temperature reduced RCA-α expression. Under low water availability, Upland showed lower RCA-α and higher RCA-β expression, whereas expression in Pima did not change.

### Plant growth and biomass allocation

Plants under low water availability showed 19.9% reduction in aboveground biomass compared to plants grown under high water availability (χ^2^ = 7.67, P = 0.006). Upland cotton produced 46.8% lower aboveground biomass than Pima cotton (χ^2^ = 4.96, P = 0.026; Fig. 6a,b). The effects of growth temperature and all interactions were not significant (P > 0.05 in all cases; Supplementary Table S6). Belowground biomass and root:shoot ratio differed between species (χ^2^ = 29.15, P < 0.001 and χ^2^ = 15.10, P < 0.001, respectively) and were unaffected by growth temperature, water availability, or their interactions (P > 0.05 in all cases; Supplementary Table S6). Compared with Pima cotton, Upland cotton produced approximately 72.9% less belowground biomass (Fig. 6c,d) and showed a 44.1% lower root:shoot ratio (Fig. 6e,f).

**Fig. 6.**
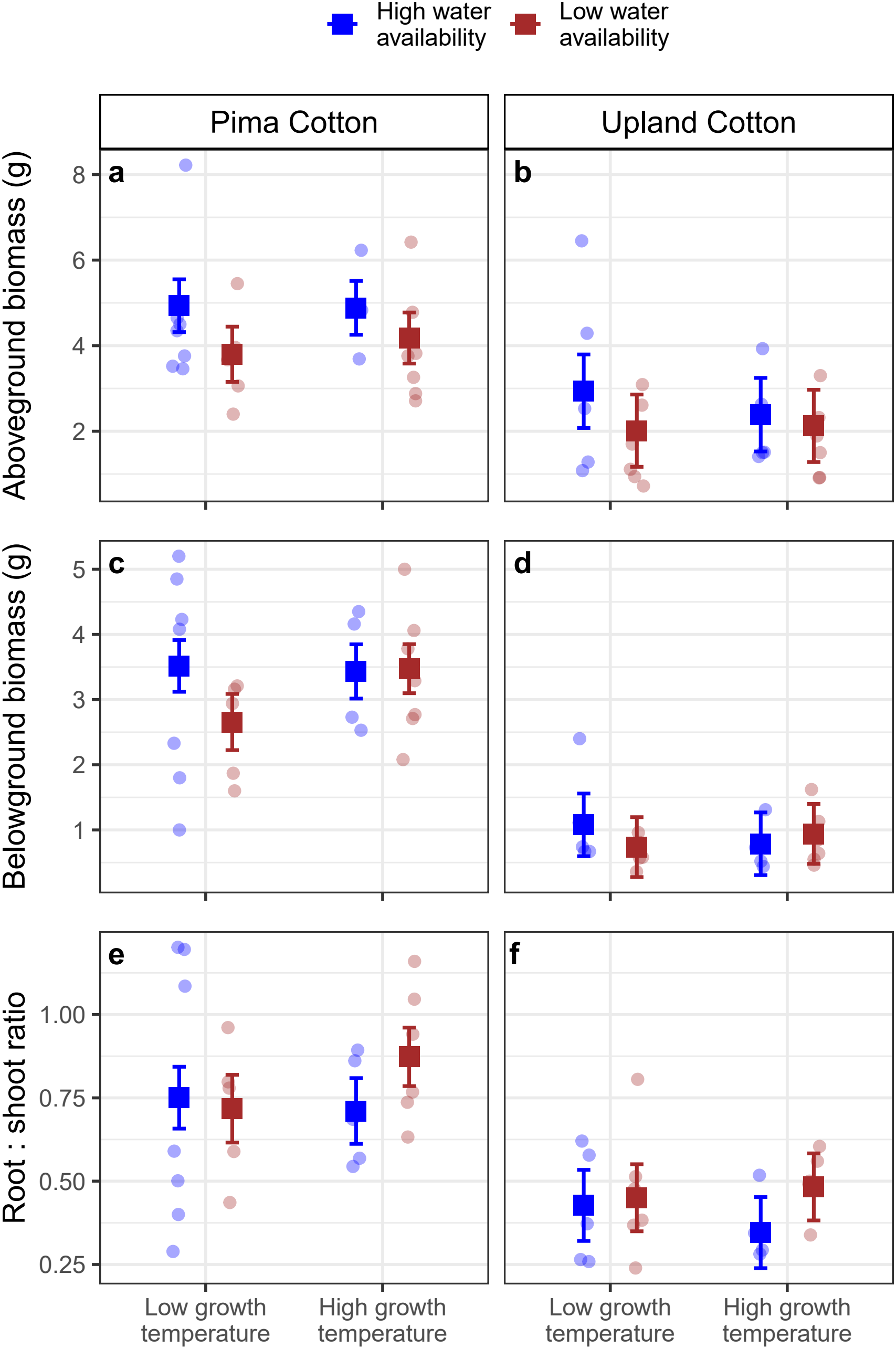
Biomass of Pima (*Gossypium barbadense*; left panels) and Upland (*Gossypium hirsutum*; right panels) cotton. Aboveground biomass in Pima (a) and Upland (b). Belowground biomass in Pima (c) and Upland (d). Root: shoot ratio in Pima (e) and Upland (f). The measurement was taken destructively at harvest. Squares show marginal means ± SE estimated from linear mixed models, circles show individual plant measurements (n = 5–6 per treatment). Alt text: Six dot plots. Low water availability reduced aboveground biomass in both species, and growth temperature had no effect. Upland had less aboveground and belowground biomass and a lower root to shoot ratio than Pima.

## Discussion

Both cotton species acclimated to high growth temperature by shifting the thermal optimum of A_sat_ and V_cmax_, although the T_opt_ shift of V_cmax_ occurred only under high water availability. Unlike most C_3_ species, in which capacity at a common reference temperature declines or is unchanged with warming (Kattge and Knorr, 2007; Smith and Dukes, 2017; Smith and Keenan, 2020), cotton increased V_cmax25_ and J_max25_ by 49% and 40%, respectively, without additional Rubisco.

Low water availability reduced Rubisco only at low growth temperature and did not reduce V_cmax25_. The species differed mainly in RCA regulation, with Upland, but not Pima, shifting expression from RCA-α toward RCA-β under low water availability. Thus, photosynthetic acclimation in cotton under concurrent high temperature and low water availability is governed by coordinated adjustment of carboxylation capacity, Rubisco investment and RCA regulation.

### Cotton photosynthesis acclimated to high growth temperature by shifting the thermal optimum and increasing biochemical capacity

Plants grown at high temperature increased the T_opt_ of A_sat_ by 1.3 °C and maintained A_sat_ when measured at their respective growth temperature, indicating an adjustment of photosynthetic temperature responses under elevated growth temperature (Way and Yamori, 2014). This acclimation was accompanied by increases in photosynthetic biochemical capacity. The V_cmax25_ and J_max25_ increased by 49% and 40%, respectively, along with higher V_cmax_ and J_max_ at their thermal optima in both species. Higher V_cmax_ and J_max_ at their thermal optima are consistent with increased capacity at growth temperature in warm-grown C_3_ plants (Kumarathunge et al., 2019; Smith and Keenan, 2020), whereas the increase at 25 °C contrasts with the decline or lack of change typically reported (Kattge and Knorr, 2007; Smith and Dukes, 2017). However, the magnitude of thermal adjustment was modest, with an 8 °C increase in growth temperature resulting in only a 1.3 °C increase in T_opt_ of A_sat_. Since our lower growth temperature treatment (32/24 °C) was already in a warmer range, this may have triggered a partial upward adjustment of T_opt_, thereby limiting additional shifts in thermal optima under the higher growth temperature treatment.

The two major biochemical components of photosynthesis differed in thermal plasticity. Both V_cmax_ and J_max_ showed peaked responses to leaf temperature, with J_max_ reaching its optimum at a lower temperature than V_cmax_, consistent with previous observations across species (Dreyer *et al*., 2001; Medlyn *et al*., 2002; Sargent *et al*., 2024). The T_opt_ of V_cmax_ increased by 1.8 °C at high growth temperature under high water availability, indicating biochemical acclimation that maintains carboxylation at high temperature, possibly through enhanced Rubisco activation (Salvucci and Crafts-Brandner, 2004). In contrast, the T_opt_ of J_max_ remained stable across all treatments, suggesting limited plasticity in electron transport, potentially due to the temperature sensitivity of thylakoid membrane stability and associated photochemical processes (Sharkey, 2005; Posch *et al*., 2019). Therefore, high growth temperature primarily extended the temperature range of carboxylation rather than shifting the temperature sensitivity of RuBP regeneration.

The balance between these two processes was also altered by growth temperature, as high-temperature grown plants showed reduced J_max25_:V_cmax25_ ratios, consistent with the observed pattern of declining electron transport capacity relative to carboxylation capacity under high growth temperatures across species (Hikosaka *et al*., 2006; Kattge and Knorr, 2007). Across measurement temperatures, the ratio declined more rapidly in plants grown at low temperature (Supplementary Fig. S2), indicating a higher relative limitation of RuBP regeneration compared with carboxylation as leaf temperature increased. In contrast, high-temperature grown plants maintained a slower decline, suggesting acclimation of photosynthetic machinery through coordinated adjustments in electron transport and carboxylation capacities (Kattge and Knorr, 2007; Smith and Keenan, 2020). The increase in V_cmax25_, however, contrasts with the reductions in photosynthetic capacity reported across varying growth temperature environments (Ali *et al*., 2015), suggesting that cotton increases rather than downregulates carboxylation capacity as a part of its acclimation response.

### Carboxylation capacity increased without additional Rubisco investment

Contrary to our hypothesis that V_cmax25_ and J_max25_ would remain unchanged or decline under high growth temperature, they increased by 49% and 40%, respectively, whereas Rubisco concentration was unchanged. Since these values are compared at a common temperature, the increase reflects acclimation to growth temperature. Apparent carboxylation capacity per unit Rubisco therefore increased. This may reflect a higher Rubisco activation state, altered Rubisco kinetic properties or higher mesophyll conductance, which our A–Ci based estimates cannot separate from changes in enzyme amount. We also predicted that low water availability would reduce C_i_ and thereby increase Rubisco investment, but C_i_/C_a_ was unaffected by water availability. Low water availability reduced Rubisco at low but not at high growth temperature (Fig. 4g,h), while V_cmax25_ was unaffected by water at either temperature, suggesting that acclimation to high temperature buffered Rubisco against water limitation. C_i_/C_a_ was 5.8% lower in high temperature grown plants, while g_sw_ under high water availability was unchanged, indicating faster biochemical depletion of CO_2_ rather than stomatal limitation.

Several mechanisms could explain the higher carboxylation capacity per unit Rubisco. First, a larger fraction of Rubisco catalytic sites may have been active. RCA in cotton is thermally labile (Crafts-Brandner and Salvucci, 2000; Salvucci and Crafts-Brandner, 2004), but high growth temperature reduced RCA-α expression 2.7-fold. Greater activation is therefore unlikely to reflect more RCA-α transcript and may instead involve post-transcriptional control of activase (DeRidder and Salvucci, 2007) or the relative shift toward RCA-β (Fig. 5). Second, V_cmax_ estimated from A/Ci curves assumes infinite mesophyll conductance (gm). Any limitation imposed by finite gm is therefore attributed to V_cmax_, and an increase in gm at high growth temperature would raise apparent V_cmax_ without additional Rubisco (von Caemmerer and Evans, 2015). Finally, the reduction in Rubisco under low water availability without a corresponding decline in V_cmax_ may reflect reallocation of nitrogen away from inactive Rubisco while maintaining carboxylation capacity (Perdomo *et al*., 2017).

Rubisco is the largest single sink for leaf nitrogen in C_3_ plants (Evans, 1989), so the increase in V_cmax25_ without a corresponding increase in Rubisco content implies that high temperature grown cotton achieved greater carboxylation capacity per unit of Rubisco nitrogen (Evans and Clarke, 2019). Whether this translated into higher photosynthetic nitrogen use efficiency could not be determined, because leaf nitrogen was not measured. This finding is relevant to how photosynthetic capacity is represented in terrestrial biosphere models, which commonly derive V_cmax25_ from leaf nitrogen by assuming a fixed fraction of that nitrogen is invested in Rubisco or set it by plant functional type (Rogers, 2014). Both approaches assume a stable relationship between V_cmax25_ and Rubisco investment, whereas our results suggest that this relationship can change with growth temperature.

### Low water availability did not downregulate biochemical capacity but constrained the thermal shift of carboxylation

Water limitation typically constrains photosynthesis by reducing C_i_ and Rubisco activity, limiting the demand for ATP and NADPH, and generating reactive oxygen species that damage the electron transport chain, thereby reducing V_cmax_ and J_max_ (Grossiord *et al*., 2020; Gupta *et al*., 2020; Qiao *et al*., 2024). We therefore expected low water availability, particularly in combination with high growth temperature, to reduce photosynthetic capacity at a common reference temperature (V_cmax25_ and J_max25_) and limit acclimation. Contrary to this expectation, neither V_cmax25_ nor J_max25_ was reduced by low water availability in either species. At growth temperature, g_sw_ was not reduced, and A_sat_ was maintained in Pima and increased by 69.5% in Upland. C_i_/C_a_ was also unaffected by water availability. Without consistent stomatal closure in response to water availability, the leaf warming and low C_i_ pathways through which water limitation was expected to interact with growth temperature were largely not engaged, so the increase in biochemical capacity at high growth temperature was maintained under low water availability.

Water availability did, however, constrain the thermal shift of carboxylation. Increased growth temperature increased the T_opt_ of V_cmax_ only under high water availability. Under low water availability, T_opt_ of V_cmax_ was already slightly higher at low growth temperature, and did not increase further at high growth temperature. Because g_sw_ at growth temperature was not reduced by low water availability, this is unlikely to reflect sustained leaf warming. It may instead reflect leaf warming during transient stomatal closure between irrigation events, which our single-time-point measurements would not capture (Sharkey, 2005; Marchin et al., 2022), or a direct effect of water limitation on carboxylation through metabolic downregulation or lower enzyme activity (Fang et al., 2023; Chen et al., 2025). Under low water availability, thermal acclimation therefore depended on increased biochemical capacity rather than on a higher thermal optimum.

### Upland and Pima cotton differed in RCA regulation and whole-plant allocation

Expression of both RCA isoforms responded to water availability in a species-specific way. Under low water availability, Upland downregulated RCA-α by 10-fold and upregulated RCA-β by 20-fold, whereas Pima maintained stable expression of both isoforms. This result supports our hypothesis of stronger molecular adjustment in Upland, the species grown across a broader range of environments. Consistent with our findings, DeRidder and Salvucci (2007) observed reduced RCA-α transcript abundance with maintained RCA-β expression in Upland cotton under heat stress and proposed that this adjustment helps restore steady-state activase levels. In contrast to our prediction, however, the isoform shift in our study was driven by water availability rather than growth temperature.

The two cotton RCA isoforms are encoded by separate genes (Salvucci *et al*., 2003) and differ in regulatory properties - the larger α isoform carries a C-terminal extension that confers redox regulation through thioredoxin (Portis, 2003). A shift toward RCA-β could therefore make Rubisco activation less dependent on chloroplast redox status when electron flow is disturbed by water limitation. RCA-β has also been associated with greater thermostability (Scafaro *et al*., 2019) although which isoform is more thermostable varies among species. The stability of RCA expression in Pima suggests a more conservative regulatory strategy. Since V_cmax_ responses did not differ between species, the two species may reach similar carboxylation capacity through different molecular routes.

Whole-plant carbon allocation also differed between species. Compared with Pima, Upland produced 46.8% less aboveground biomass, 72.9% less belowground biomass, and had a 44.1% lower root : shoot ratio. Neither growth temperature nor water availability affected biomass allocation. Under combined high temperature and low water availability, Pima increased g_sw_, whereas Upland reduced it. The larger root system of Pima may support the water supply needed to sustain high g_sw_ and transpirational cooling, whereas Upland, with a smaller root system, may instead limit water loss through stomatal regulation. Upland also increased A_sat_ under low water availability at both growth temperatures. In both species, low water availability reduced aboveground biomass, whereas growth temperature had no effect, so leaf-level photosynthetic homeostasis did not fully translate into biomass homeostasis. These contrasting strategies, root investment and transpirational cooling in Pima versus stomatal and RCA regulation in Upland, are consistent with the adaptation of Pima under hot, irrigated conditions and the cultivation of Upland across a broader range of environments.

In conclusion, both cotton species acclimated to high growth temperature by raising the thermal optimum of photosynthesis and increasing V_cmax25_ without additional Rubisco investment, and this capacity was maintained under low water availability, although the species reached it through contrasting strategies. These results have two implications. For modelling, the relationship between V_cmax25_ and nitrogen invested in Rubisco, which is typically held constant when V_cmax25_ is derived from leaf nitrogen, may change with growth temperature, so acclimation of photosynthetic capacity in cotton may be underestimated by relationships derived across species. For breeding, Rubisco activation rather than Rubisco abundance emerges as a key acclimation mechanism, therefore measurements of Rubisco activation state and RCA protein will be needed to test whether species-specific regulation of RCA isoforms can be exploited to improve cotton resilience to warmer and drier climates.

## Supplementary data

Fig. S1 Activation energy (H_a_) and rate at the thermal optimum (k_opt_) of V_cmax_ and J_max_ in Pima and Upland cotton across growth temperature and water availability treatments.

Fig. S2 Relationship between J_max_: V_cmax_ and leaf temperature in plants grown at low and high growth temperature, pooled across species and water availability treatments.

Table S1 Effects of growth temperature, water availability and species on leaf gas exchange measured at growth temperature.

Table S2 Effects of growth temperature, water availability and species on parameters of the temperature response of A_sat_.

Table S3 Effects of growth temperature, water availability and species on temperature-response parameters of V_cmax_ and J_max_.

Table S4 Effects of growth temperature, water availability and species on photosynthetic capacity at 25 °C (V_cmax25_ and J_max25_) and Rubisco concentration.

Table S5 Effects of growth temperature, water availability and species on Rubisco activase isoform expression.

Table S6 Effects of growth temperature, water availability and species on plant biomass.

## Acknowledgements

We would like to thank the members of the EcoHealth Lab at Texas Tech University for their support during plant growth and experimental setup, as well as for their constructive feedback on the manuscript. We also thank Dr. Jennifer Smith and Dr. Mauricio Ulloa for providing the cotton seeds used in this study.

## Author contributions

PD: conceptualization, methodology, investigation, formal analysis, data curation, visualization, writing – original draft, writing – review & editing. NGS: conceptualization, methodology, supervision, resources, writing – review & editing. NVG: conceptualization, supervision, funding acquisition, resources, writing – review & editing.

## Data availability

The data and code that support the findings of this study are publicly available in Zenodo at https://doi.org/10.5281/zenodo.24201821.

## References

Ali AA, Xu C, Rogers A, et al. 2015. Global-scale environmental control of plant photosynthetic capacity. Ecological Applications 25, 2349–2365.

Bates D, Mächler M, Bolker B, Walker S. 2015. Fitting linear mixed-effects models using lme4. Journal of Statistical Software 67, 1–48.

Benomar L, Moutaoufik MT, Elferjani R, Isabel N, DesRochers A, El Guellab A, Khlifa R, Idrissi Hassania LA. 2019. Thermal acclimation of photosynthetic activity and RuBisCO content in two hybrid poplar clones. PLoS ONE 14, e0206021.

Berry J, Björkman O. 1980. Photosynthetic response and adaptation to temperature in higher plants. Annual Review of Plant Physiology 31, 491–543.

Carmo-Silva AE, Gore MA, Andrade-Sanchez P, French AN, Hunsaker DJ, Salvucci ME. 2012. Decreased CO_2_ availability and inactivation of Rubisco limit photosynthesis in cotton plants under heat and drought stress in the field. Environmental and Experimental Botany 83, 1–11.

Cavanagh AP, Slattery R, Kubien DS. 2022. Temperature-induced changes in *Arabidopsis* Rubisco activity and isoform expression. Journal of Experimental Botany 74, 651–663.

Chen Y, Liang K, Cui B, Hou J, Rosenqvist E, Fang L, Liu F. 2025. Incorporating the temperature responses of stomatal and non-stomatal limitations to photosynthesis improves the predictability of the unified stomatal optimization model for wheat under heat stress. Agricultural and Forest Meteorology 362, 110381.

Crafts-Brandner SJ, Salvucci ME. 2000. Rubisco activase constrains the photosynthetic potential of leaves at high temperature and CO_2_. Proceedings of the National Academy of Sciences, USA 97, 13430–13435.

Croce R, Carmo-Silva E, Cho YB, et al. 2024. Perspectives on improving photosynthesis to increase crop yield. Plant Cell 36, 3944–3973.

Degen GE, Orr DJ, Carmo-Silva E. 2021. Heat-induced changes in the abundance of wheat Rubisco activase isoforms. New Phytologist 229, 1298–1311.

DeRidder BP, Salvucci ME. 2007. Modulation of Rubisco activase gene expression during heat stress in cotton (*Gossypium hirsutum* L.) involves post-transcriptional mechanisms. Plant Science 172, 246–254.

Dreyer E, Le Roux X, Montpied P, Daudet FA, Masson F. 2001. Temperature response of leaf photosynthetic capacity in seedlings from seven temperate tree species. Tree Physiology 21, 223–232.

Duursma RA. 2015. Plantecophys – an R package for analysing and modelling leaf gas exchange data. PLoS ONE 10, e0143346.

Elzhov TV, Mullen KM, Spiess A-N, Bolker B. 2023. minpack.lm: R interface to the Levenberg– Marquardt nonlinear least-squares algorithm found in MINPACK, plus support for bounds. R package version 1.2–4. https://cran.r-project.org/web/packages/minpack.lm/index.html.

Evans JR. 1989. Photosynthesis and nitrogen relationships in leaves of C_3_ plants. Oecologia 78, 9–19.

Evans JR, Clarke VC. 2019. The nitrogen cost of photosynthesis. Journal of Experimental Botany 70, 7–15.

Fang L, Martre P, Jin K, Du X, van der Putten PEL, Yin X, Struik PC. 2023. Neglecting acclimation of photosynthesis under drought can cause significant errors in predicting leaf photosynthesis in wheat. Global Change Biology 29, 505–521.

Farquhar GD, von Caemmerer S, Berry JA. 1980. A biochemical model of photosynthetic CO_2_ assimilation in leaves of C_3_ species. Planta 149, 78–90.

Feller U, Crafts-Brandner SJ, Salvucci ME. 1998. Moderately high temperatures inhibit ribulose- 1,5-bisphosphate carboxylase/oxygenase (Rubisco) activase-mediated activation of Rubisco. Plant Physiology 116, 539–546.

Fox J, Weisberg S. 2018. An R companion to applied regression. Thousand Oaks, CA, USA: SAGE Publications.

Gao M, Xu B, Wang Y, Zhou Z, Hu W. 2021. Quantifying individual and interactive effects of elevated temperature and drought stress on cotton yield and fibre quality. Journal of Agronomy and Crop Science 207, 422–436.

Gesch RW, Kang I-H, Gallo-Meagher M, Vu JCV, Boote KJ, Allen LH Jr, Bowes G. 2003. Rubisco expression in rice leaves is related to genotypic variation of photosynthesis under elevated growth CO_2_ and temperature. Plant, Cell & Environment 26, 1941–1950.

Gjindali A, Johnson GN. 2023. Photosynthetic acclimation to changing environments. Biochemical Society Transactions 51, 473–486.

Grossiord C, Buckley TN, Cernusak LA, Novick KA, Poulter B, Siegwolf RTW, Sperry JS, McDowell NG. 2020. Plant responses to rising vapor pressure deficit. New Phytologist 226, 1550–1566.

Gupta A, Rico-Medina A, Caño-Delgado AI. 2020. The physiology of plant responses to drought. Science 368, 266–269.

Hartig F, Lohse L, Leite MdS, Werneke C. 2026. DHARMa: residual diagnostics for hierarchical (multi-level/mixed) regression models. R package version 0.5.0. https://cran.r-project.org/web/packages/DHARMa/index.html.

Hatfield JL, Prueger JH. 2015. Temperature extremes: effect on plant growth and development. Weather and Climate Extremes 10, 4–10.

Hikosaka K, Ishikawa K, Borjigidai A, Muller O, Onoda Y. 2006. Temperature acclimation of photosynthesis: mechanisms involved in the changes in temperature dependence of photosynthetic rate. Journal of Experimental Botany 57, 291–302.

Imakumbili MLE. 2019. Making water stress treatments in pot experiments: an illustrated step-by-step guide. https://www.protocols.io/view/making-water-stress-treatments-in-pot-experiments-2xdgfi6. [accessed 26 August 2025].

IPCC. 2023. Climate change 2021 – the physical science basis. Working Group I contribution to the Sixth Assessment Report of the Intergovernmental Panel on Climate Change. Cambridge, UK: Cambridge University Press.

Jordan DB, Ogren WL. 1984. The CO_2_/O_2_ specificity of ribulose 1,5-bisphosphate carboxylase/oxygenase. Planta 161, 308–313.

June T, Evans JR, Farquhar GD. 2004. A simple new equation for the reversible temperature dependence of photosynthetic electron transport: a study on soybean leaf. Functional Plant Biology 31, 275–283.

Kattge J, Knorr W. 2007. Temperature acclimation in a biochemical model of photosynthesis: a reanalysis of data from 36 species. Plant, Cell & Environment 30, 1176–1190.

Kittock DL. 1979. Pima and Upland cotton response to irrigation management. Agronomy Journal 71, 617–619.

Kumarathunge DP, Medlyn BE, Drake JE, et al. 2019. Acclimation and adaptation components of the temperature dependence of plant photosynthesis at the global scale. New Phytologist 222, 768–784.

Law RD, Crafts-Brandner SJ, Salvucci ME. 2001. Heat stress induces the synthesis of a new form of ribulose-1,5-bisphosphate carboxylase/oxygenase activase in cotton leaves. Planta 214, 117–125.

Lenth RV, Banfai B, Bolker B, et al. 2025. emmeans: estimated marginal means, aka least-squares means. R package version 1.11.2-8. https://cran.r-project.org/web/packages/emmeans/index.html.

Lin Y-S, Medlyn BE, Ellsworth DS. 2012. Temperature responses of leaf net photosynthesis: the role of component processes. Tree Physiology 32, 219–231.

Lu Z, Percy RG, Qualset CO, Zeiger E. 1998. Stomatal conductance predicts yields in irrigated Pima cotton and bread wheat grown at high temperatures. Journal of Experimental Botany 49, 453–460.

Marchin RM, Backes D, Ossola A, Leishman MR, Tjoelker MG, Ellsworth DS. 2022. Extreme heat increases stomatal conductance and drought-induced mortality risk in vulnerable plant species. Global Change Biology 28, 1133–1146.

Medlyn BE, Dreyer E, Ellsworth D, et al. 2002. Temperature response of parameters of a biochemically based model of photosynthesis. II. A review of experimental data. Plant, Cell & Environment 25, 1167–1179.

Merilo E, Yarmolinsky D, Jalakas P, Parik H, Tulva I, Rasulov B, Kilk K, Kollist H. 2018. Stomatal VPD response: there is more to the story than ABA. Plant Physiology 176, 851–864.

Oishy MN, Shemonty NA, Fatema SI, Mahbub S, Mim EL, Hasan Raisa MB, Anik AH. 2025. Unravelling the effects of climate change on the soil–plant–atmosphere interactions: a critical review. Soil & Environmental Health 3, 100130.

Perdomo JA, Capó-Bauçà S, Carmo-Silva E, Galmés J. 2017. Rubisco and Rubisco activase play an important role in the biochemical limitations of photosynthesis in rice, wheat, and maize under high temperature and water deficit. Frontiers in Plant Science 8, 490.

Pilon C, Snider JL, Sobolev V, Chastain DR, Sorensen RB, Meeks CD, Massa AN, Walk T, Singh B, Earl HJ. 2018. Assessing stomatal and non-stomatal limitations to carbon assimilation under progressive drought in peanut (*Arachis hypogaea* L.). Journal of Plant Physiology 231, 124–134.

Portis AR. 2003. Rubisco activase – Rubisco’s catalytic chaperone. Photosynthesis Research 75, 11–27.

Posch BC, Kariyawasam BC, Bramley H, Coast O, Richards RA, Reynolds MP, Trethowan R, Atkin OK. 2019. Exploring high temperature responses of photosynthesis and respiration to improve heat tolerance in wheat. Journal of Experimental Botany 70, 5051–5069.

Prentice IC, Dong N, Gleason SM, Maire V, Wright IJ. 2014. Balancing the costs of carbon gain and water transport: testing a new theoretical framework for plant functional ecology. Ecology Letters 17, 82–91.

Qiao M, Hong C, Jiao Y, Hou S, Gao H. 2024. Impacts of drought on photosynthesis in major food crops and the related mechanisms of plant responses to drought. Plants 13, 1808.

R Core Team. 2025. R: a language and environment for statistical computing, v.4.5.2. Vienna, Austria: R Foundation for Statistical Computing. https://www.R-project.org/.

Rogers A. 2014. The use and misuse of V_c,max_ in Earth System Models. Photosynthesis Research 119, 15–29.

Saathoff AJ, Welles J. 2021. Gas exchange measurements in the unsteady state. Plant, Cell & Environment 44, 3509–3523.

Sage RF, Kubien DS. 2007. The temperature response of C_3_ and C_4_ photosynthesis. Plant, Cell & Environment 30, 1086–1106.

Salvucci ME, Crafts-Brandner SJ. 2004. Inhibition of photosynthesis by heat stress: the activation state of Rubisco as a limiting factor in photosynthesis. Physiologia Plantarum 120, 179–186.

Salvucci ME, van de Loo FJ, Stecher D. 2003. Two isoforms of Rubisco activase in cotton, the products of separate genes not alternative splicing. Planta 216, 736–744.

Sargent D, Amthor JS, Stinziano JR, Evans JR, Whitney SM, Bange MP, Tissue DT, Conaty WC, Sharwood RE. 2024. The importance of species-specific and temperature-sensitive parameterisation of A/C_i_ models: a case study using cotton (*Gossypium hirsutum* L.) and the automated ‘OptiFitACi’ R-package. Plant, Cell & Environment 47, 1701–1715.

Scafaro AP, Gallé A, Van Rie J, Carmo-Silva E, Salvucci ME, Atwell BJ. 2016. Heat tolerance in a wild *Oryza* species is attributed to maintenance of Rubisco activation by a thermally stable Rubisco activase ortholog. New Phytologist 211, 899–911.

Scafaro AP, Bautsoens N, den Boer B, Van Rie J, Gallé A. 2019. A conserved sequence from heat-adapted species improves Rubisco activase thermostability in wheat. Plant Physiology 181, 43–54.

Sharkey TD. 2005. Effects of moderate heat stress on photosynthesis: importance of thylakoid reactions, rubisco deactivation, reactive oxygen species, and thermotolerance provided by isoprene. Plant, Cell & Environment 28, 269–277.

Smith NG, Dukes JS. 2017. Short-term acclimation to warmer temperatures accelerates leaf carbon exchange processes across plant types. Global Change Biology 23, 4840–4853.

Smith NG, Keenan TF. 2020. Mechanisms underlying leaf photosynthetic acclimation to warming and elevated CO_2_ as inferred from least-cost optimality theory. Global Change Biology 26, 5202–5216.

von Caemmerer S, Evans JR. 2015. Temperature responses of mesophyll conductance differ greatly between species. Plant, Cell & Environment 38, 629–637.

Way DA, Yamori W. 2014. Thermal acclimation of photosynthesis: on the importance of adjusting our definitions and accounting for thermal acclimation of respiration. Photosynthesis Research 119, 89–100.

Wickham H. 2009. ggplot2: elegant graphics for data analysis. New York, NY, USA: Springer.

Witt TW, Ulloa M, Schwartz RC, Ritchie GL. 2020. Response to deficit irrigation of morphological, yield and fiber quality traits of upland (*Gossypium hirsutum* L.) and Pima (*G. barbadense* L.) cotton in the Texas High Plains. Field Crops Research 249, 107759.

Yamori W, Hikosaka K, Way DA. 2014. Temperature response of photosynthesis in C_3_, C_4_, and CAM plants: temperature acclimation and temperature adaptation. Photosynthesis Research 119, 101–117.

Zhou S, Wu S, Gao J, Liu L, Wang J, Yan R, Li B. 2026. What drives the compound drought and heat events? A dynamic perspective. Weather and Climate Extremes 51, 100863.

